# ECG-guided reconstruction of cardiac optical signals with optical calibration

**DOI:** 10.64898/2026.11.30.770302

**Authors:** Mishu Devadasan, Junhan Xiao, Prasanth Tata, Hyunsuk Ko, Hung Cao, Juhyun Lee

**Author notes:** Corresponding author: Juhyun Lee, Joint Department of Bioengineering, The University of Texas at Arlington, Arlington, TX 76019, USA.

## Abstract

Assessing bioactive materials for cardiac repair requires understanding their effects on cell–cell interactions and electrical activity. Optical mapping visualizes this activity across cardiac tissue. We investigated whether electrocardiography (ECG) and measured optical reference beats could reconstruct cardiac optical signals under control and bioactive peptide-treated conditions. We analyzed publicly available ECG and optical mapping recordings from guinea pig ventricles, including recordings annotated as exposure to 10 μM βadp1 for 10 minutes. This peptide inhibits sodium channel β1-mediated cell adhesion and has been reported to slow cardiac conduction. The dataset comprised 59 nonoverlapping, 300-ms heartbeat windows from 13 recordings. Two beats per recording supplied optical calibration, while ECG provided timing information. We evaluated the remaining 33 beats in total using models trained on other recordings, withholding their optical signals from the predictor. With this calibration-assisted approach (CaliMap), the neural model achieved recording-averaged structural similarity index (SSIM) values of 0.927 under control conditions and 0.887 under βadp1-treated conditions. Corresponding mean absolute errors (MAE) were 0.0275 and 0.0291 on 0–1 normalized optical signals. ECG-derived activation times were within 3 ms of measured optical activation for all 33 test beats. Mean absolute differences were 0.1 ms for activation spread across all 33 beats and 2.1 ms for action potential duration at 50% recovery (APD50) in the 25 beats with measurable recovery in both signals. In controls, ECG alone yielded an SSIM of 0.409 and an MAE of 0.114. An ECG-aligned optical template with gain and offset yielded an SSIM of 0.925 and an MAE of 0.0289. These findings support reconstruction of additional beats using optical references from the same recording.

## Introduction

Understanding how bioactive interventions affect cardiac function requires measurements of coordinated tissue activity. Quantitative imaging and computational analysis have enabled increasingly detailed assessment of cardiac responses, including changes in contractile function following pharmacological treatment.^1^ For electrical function, optical mapping provides spatially resolved fluorescence measurements that reveal the timing and spread of activation across cardiac tissue. Combined with ECG, these measurements can connect changes in tissue-level propagation with electrical features observed across the preparation.^2,3^

Optical mapping requires appropriate imaging conditions and careful signal processing. Contraction-related motion can distort fluorescence signals during optical mapping,^4^ and high illumination intensities can alter the recorded signals.^5^ ECG provides a complementary measurement that can be acquired during intervals between optical recordings. Integrated ECG and optical-mapping systems have demonstrated the practical value of collecting both signals, while recent ECG platforms have supported functional assessment under controlled pharmacological and environmental conditions.^2,6^ These complementary measurements motivate investigation of whether limited optical reference data can be combined with electrical timing information to reconstruct additional optical beats.

A calibration-assisted approach uses measured optical beats to establish spatial and temporal reference patterns for a particular recording. ECG-derived timing can then align these patterns with other cardiac cycles, while computational models estimate changes relative to the references. The underlying assumption is that sufficient structure is shared among beats recorded under similar conditions. Therefore, the central question is how accurately additional beats can be reconstructed when the available inputs consist of ECG data and a small, explicitly defined optical calibration set. Assessing this task also requires determining whether a deep learning model provides useful corrections beyond what a directly aligned optical template can deliver.

Bioactive modulation of cell–cell adhesion provides a relevant biological setting for this investigation. The sodium-channel β1 subunit contributes to intercellular adhesion associated with cardiac impulse propagation. Veeraraghavan and colleagues developed βadp1, a peptide that inhibits β1-mediated adhesion, and showed that treatment widened perinexal clefts and slowed conduction in guinea pig ventricles.^3^ The associated ECG and optical recordings provide an opportunity to examine reconstruction under control and peptide-treated conditions. Here, the peptide serves as a biological perturbation for evaluating the reconstruction method.

In this study, we explore how ECG-guided methods can reconstruct normalized cardiac optical signals from a subset of these publicly available recordings.^3^ Two measured optical beats from each target recording supply calibration, while the optical signals of the evaluated beats are withheld from the predictor. We assess the effects of timing alignment and compare a deep learning reconstruction model with an ECG-aligned template method using matched optical calibration. The recording-wise evaluation examines models trained on other recordings, while a separate ECG-only analysis assesses reconstruction without relying on optical references from the target recording. We refer to this calibration-assisted approach as CaliMap.

The objective is to establish the accuracy and information requirements of this calibration-assisted task. Spatial electrical measurements can be especially helpful when evaluating cardiac biomaterials, as demonstrated by optical-mapping studies of conductive hydrogels used for myocardial repair.^7^ Establishing the capabilities and limitations of reconstruction in the present peptide-treated dataset can inform future studies of functional assessment in cardiac tissues exposed to bioactive materials and regenerative interventions.

## Methods

### Data Source

We reanalyzed publicly available ECG and optical mapping recordings from isolated Langendorff-perfused guinea pig hearts.^3,8^ In the original study, volume-conducted ECG was sampled at 1 kHz, and voltage-sensitive fluorescence was recorded at 1,000 frames/s with cardiac motion reduced by chemical and mechanical means. The retained subset included 11 control recordings with intrinsic rhythm and two recordings annotated as exposure to 10 µM βadp1 for 10 min. One treated recording was paced at a 300-ms cycle length, and the other showed intrinsic rhythm. The original publication describes the full acquisition protocol and animal ethics approval.^3^

### Data Extraction

Each optical recording consisted of a header file and a binary data file. Data were stored as big-endian 16-bit integers arranged as frames × 2,501 channels. The first 2,500 channels were reshaped into a 50 × 50 pixel image per frame, and the final channel contained an auxiliary electrical trace used for alignment. Each acquisition comprised 2,048 frames sampled at 1,000 frames/s (≈2 s). We used tab-separated LabChart exports that retained the header at each acquisition block boundary. The model ECG came from LabChart signal channel 3, the fourth numeric column when time is included.

### ECG–Optical Synchronization

The ECG and optical recordings were acquired on separate systems. For each compatible LabChart block, the nominal ECG position was calculated by subtracting the block start time from the optical header timestamp, which had 1-s resolution.

We refined alignment by maximizing absolute Pearson correlation between LabChart channel 3 and the auxiliary electrical trace within ±30 s of the nominal position. Matching excluded non-finite samples and auxiliary values (|ADC| ≥ 32,000). Eligible matches required at least 75% overlap and |r| ≥ 0.98 across the acquisition. Both signals were sampled at 1 kHz. We estimated one offset per 2,048-sample acquisition and fixed ECG polarity across all folds using the majority correlation sign in the seven historical control training recordings.

The waveform-selected positions were 1.55–2.59 s earlier than the nominal positions. We checked all 59 retained windows for residual electrical lag over a ±20 ms range. Recording-level median |r| ranged from 0.989 to 1.000, and the lowest window |r| was 0.862 (Recording 4; Supplementary Figure S1). Exact beat identity lacked hardware-trigger confirmation.

### Signal Processing

Each 300-ms optical window was smoothed independently with a Gaussian filter (σ = 1.5 samples) and sign-inverted so that depolarization appeared as an increase. For each recording, the 5th and 95th percentiles of every pixel were computed from the pooled samples of both calibration windows in the primary analysis, and these values were used to scale all windows in that recording. The percentile range was floored at 1 raw unit, and normalized values were clipped to 0–1. We averaged nonoverlapping blocks of 3 frames and 2 × 2 pixels, yielding 100 time points on a 25 × 25 grid per window. For the one-versus-two-beat comparison, both conditions used the same normalization derived from the first calibration beat. For ECG, internal gaps of at most 10 ms were linearly interpolated when no more than 5% of the window was missing. Each polarity-corrected ECG window was then z-scored.

### Calibration and Test Beats

The primary analysis used a retrospectively selected subset of 59 non-overlapping 300-ms windows from 13 recordings (Supplementary Figure S1). In each recording, the two chronologically first windows served as optical calibration beats (26 windows in total). The remaining 33 windows were test beats: 28 from the control recordings and 5 from the βadp1 recordings. For a test beat, the model received only that beat’s ECG and the two calibration beats and their paired ECGs from the same recording; the test beat’s measured optical signal was used only to score the reconstruction. A fourteenth recording was excluded retrospectively because its ECG contained gaps of 12–13 ms, exceeding the 10-ms interpolation limit; a sensitivity analysis including it under a 15-ms gap limit yielded a control SSIM of 0.928, compared with 0.927 for the primary analysis.

### Reconstruction Methods

#### ECG-Based Timing Estimation

The optical activation time of each calibration beat was defined as the time of maximum upstroke slope of its spatially averaged fluorescence, after smoothing with a 5-point binomial filter. The optical activation time of a test beat was then estimated from its ECG by template matching. For each calibration beat, the ECG within ±60 ms of its optical activation time (121 samples), smoothed with a 5-ms moving average, served as a template, together with its first derivative. Each template was compared with the test-beat ECG at every candidate position from 1 to 298 ms using Pearson correlation, computed only over samples available in both signals and only when at least 80% of the template overlapped the test window. The score at each position was the average of the ECG correlation and the derivative correlation, and the scores of the two calibration templates were averaged to give a joint score. The position with the highest joint score was accepted as the estimated activation time t* if (i) the joint score was at least 0.30, (ii) it exceeded the best competing position more than 15 ms away by at least 0.02, and (iii) the best positions of the two individual templates agreed with each other and with the joint position within 20 ms. Otherwise, t* was set to the median activation time of the two calibration beats. All 33 test beats met these criteria, and the fallback was never used. The test beat’s optical signal was not used at any step.

The two calibration beats were then shifted in time so that their activation times aligned with t*, and averaged to form an ECG-timed template, the starting point for the ECG-timed calibrated methods below (Figure 1).

**Figure 1.**
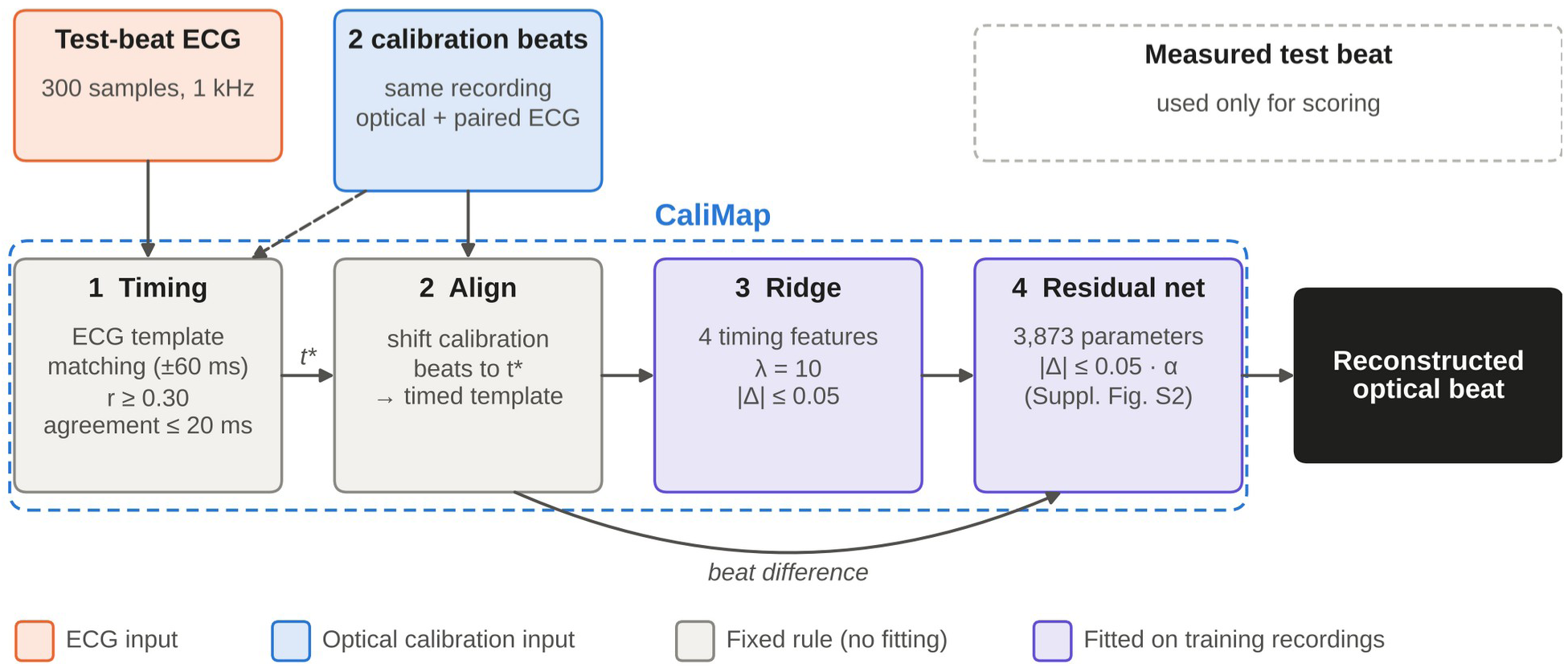
Calibration-assisted reconstruction pipeline (CaliMap). CaliMap uses the test-beat ECG and two optical calibration beats with their paired ECGs from the same recording. (1) A fixed ECG template-matching detector estimates the optical activation time t* of the test beat (±60 ms template window around the calibration upstrokes; correlation ≥ 0.30; calibration templates agree within 20 ms). (2) The calibration beats are shifted to t*, giving a mean template and the difference between the aligned calibration beats. (3) A ridge correction (4 features, λ = 10, correction ≤ 0.05) produces the baseline. (4) A residual network adds a bounded correction (Supplementary Figure S2). The measured optical signal of the test beat is used only for scoring.

#### Comparison Methods

Calibrated reconstructions were compared with simpler alternatives that used the same two calibration beats and, where applicable, the same estimated activation time t*. All fitted parameters were estimated on the training recordings only, and any tuning setting was selected on the validation recordings.

##### Fixed-time template

The two calibration beats were aligned so that their activation times fell at 150 ms and averaged, without using the test-beat ECG.

##### ECG-timed template

The calibration average aligned to t*, as described above.

##### Template with gain and offset

The ECG-timed template was multiplied by a single gain and shifted by a single offset, fitted by shrinkage regression; the candidates included no adjustment.

##### Timing ridge

A ridge regression^9^ predicted the difference between the measured beat and the ECG-timed template from four features of the template: its value, its first and second time derivatives, and time relative to t* (scaled by 150 ms). One set of coefficients was shared by all pixels and time points. Features were standardized with training-set statistics, training recordings were weighted equally, and the penalty was fixed at λ = 10 (intercept unpenalized). The predicted correction was limited to ±0.05 and the result clipped to 0–1. The test-beat ECG therefore entered only through t*.

##### Temporal warp

The ECG-timed template was deformed by five global parameters: a time shift (up to ±12 ms), a time stretch (up to ±20%), the relative weight of the two calibration beats, a gain (up to ±25%) and an offset (up to ±0.1). Parameters were fitted with L-BFGS-B^10^ from no deformation, with shrinkage selected from {0, 10⁻⁴, 10⁻³, 10⁻²}, and the same five values were applied to every test beat.

As reference points without calibration from the test recording, we also report the mean optical movie of the training recordings and the best ECG-only model.

#### Neural Residual Model

The CaliMap neural model refined the timing-ridge reconstruction (the baseline) with a small convolutional network that predicted a bounded per-pixel correction (Figure 1; Supplementary Figure S2). Four input maps — the baseline, its time derivative, the difference between the two time-aligned calibration beats, and time relative to t* — were combined by a 1 × 1 × 1 convolution. A separate branch of two 1-D convolutions (kernel size 7) encoded six ECG channels: the z-scored test-beat ECG, the calibration ECG, their difference and the time derivatives of all three. A linear layer encoded scaled t* and a constant of 1.0. The branches were merged and passed through three residual blocks,^11^ each containing a temporal convolution (kernel size 5, dilation 1, 2 or 4) and a spatial 3 × 3 convolution with SiLU activations.^12^ A final 1 × 1 × 1 convolution produced the correction, which was bounded to ±0.05 by a scaled tanh and added to the baseline, and the result was clipped to 0–1. The output layer was initialized to zero, so the untrained network returned the baseline unchanged. The network had 3,873 trainable parameters. In the timing-only model reported here, the six ECG channels were set to zero, so the test-beat ECG influenced the reconstruction only through t*.

### Training and model selection

During training, the baseline for each training recording came from a ridge model refitted without that recording, so the network learned to correct baselines it had not been fitted to; at inference, the ridge model was refitted on all training recordings. The network was trained with AdamW^13^ (learning rate 5 × 10⁻⁴, weight decay 10⁻⁴) and cosine decay^14^ to 5 × 10⁻⁵ over 600 updates, with a batch size of 2. The loss was a weighted sum of mean absolute error (weight 1.0), structural similarity loss (0.40), spatial correlation loss (0.10), spatial-gradient error (0.10), temporal-difference error (0.10), activation-time error (0.10), activation-gradient error (0.05) and a squared penalty on the correction (0.01); ECG values did not weight the loss. Every 150 updates, the correction was scaled by α ∈ {0, 0.25, 0.5, 1} (prediction = baseline + α × (clipped neural output − baseline)) and evaluated on the validation recordings. A checkpoint–scale pair was eligible only if its validation SSIM and spatial correlation were each at least the corresponding baseline value minus 10⁻⁶ and its MAE was at most the baseline MAE plus 10⁻⁶, and the eligible pair with the best composite validation score was kept (ties favoring the earlier checkpoint and smaller α). The ridge baseline (α = 0) was always eligible.

### ECG-Only Comparison

To test whether ECG alone can reconstruct the optical signal, we evaluated methods that received only the 300-sample test-beat ECG and models fitted on other recordings, with no optical data, optical timing or calibration from the test recording. Three ECG-only families were trained: electrical template matching, which matched the test ECG to ECGs from training recordings and combined their optical movies (with an electrical lag correction when selected on validation); a neural network; and kernel regression. All components, including the training-set mean movie and any optical decoders, were fitted on training recordings only, and all windows from training recordings, including their calibration windows, served as training examples. The family and its settings were selected by validation mean squared error; template matching was selected in every fold. ECG-only methods were evaluated on the same 33 test beats, cross-validation folds and normalized optical targets as the calibrated methods; for these methods the target recording’s normalization defined only the scoring label and was never applied to the predictions. As a lower reference, we also report the mean optical movie of the training recordings, which uses no information about the test beat.

### Evaluation and Statistics

#### Data splits

The primary evaluation used recording-wise cross-validation. For each of the 11 control recordings, a model was trained with that recording held out, two other control recordings used for validation and the rest used for training (11 folds, 28 control test beats). A separate drug-transfer fold trained and validated on control recordings only and tested on the five beats from the two βadp1 recordings. The βadp1 recordings supplied optical calibration during testing. Together, the folds evaluated 33 distinct test beats. A fixed split (training Recordings 1–7, validation 8–9, test 10–13; 11 test beats) is reported in Supplementary Table S2. In every fold, model parameters were fitted on training recordings and settings were selected on validation recordings. For calibrated methods, the designated optical calibration beats from each held-out recording defined its normalization. The optical signals of the held-out test beats were used only for scoring. Recording identities did not establish independent heart identities.

#### Metrics

Reconstructions were compared with the measured normalized optical signal using the structural similarity index (SSIM; 3 × 3 window, data range 1),^15^ computed for each of the 100 frames on the 25 × 25 grid and averaged across frames, and the mean absolute error (MAE) over all pixels and frames. Because recordings contributed different numbers of beats, scores were first averaged within each recording, and recordings were then weighted equally.

#### Activation and repolarization measures

For the activation maps and spread, the activation time of each pixel was defined as the time of maximum rate of rise (dF/dt) after 5-point binomial temporal smoothing, refined between 3-ms frames by parabolic interpolation of the slope peak. Activation spread was the difference between the 95th and 5th percentiles of the activation map. The optical activation time of a beat was the time of maximum upstroke slope of its spatially averaged signal, as for the calibration beats. APD50 was measured on the spatially averaged signal from activation to 50% recovery from peak; beats whose signal did not recover to 50% within the 300-ms window were excluded from this measure. For the pixel-wise error, we identified the frame of maximum upstroke slope after five-point Gaussian smoothing on the 3-ms grid. A valid activation required a normalized fluorescence range of at least 0.10, a peak slope of at least 0.001 per ms and a peak outside the first and last five frames. We averaged absolute timing errors over pixels with valid measured activation, assigning a 297-ms error when the reconstruction had no valid activation at that pixel.

#### Statistics

Control means are reported with 95% percentile bootstrap confidence intervals^16^ from 10,000 resamples of recordings. Exploratory post hoc comparisons of the neural model with four calibrated baselines used two-sided Wilcoxon signed-rank tests^17^ on per-recording differences (n = 11 control recordings), with exact p-values. Zero paired metric differences were removed before ranking. P-values were adjusted with the Holm method^18^ across the eight comparisons (four baselines × two metrics). The two βadp1 recordings were reported descriptively and not tested.

### Software and Reproducibility

Analyses were performed in Python 3.12 with NumPy 2.3.5,^19^ SciPy 1.18.1,^20^ PyTorch 2.14.0 (CPU)^21^ and scikit-image 0.26.0,^22^ which was used to compute SSIM. Figures were produced with Matplotlib 3.11.2.^23^ For each fold, model and comparator settings were frozen before the held-out test beats were scored. An independent script rescored every test prediction from the saved outputs and reproduced the reported metrics. Replaying the saved model weights and coefficients reproduced the archived predictions to within 6 × 10⁻⁸ and the ECG-estimated activation times exactly.

## Results

### ECG-based timing

The ECG template detector accepted an activation time for all 33 test beats, and the fallback was not needed. For the control beat shown in Figure 2a (Recording 7, Sample 33), the ECG-estimated activation time was 191 ms, within 1 ms of the measured optical activation at 190 ms. The fixed template placed activation at 150 ms, 40 ms before the measured upstroke. Absolute errors in ECG-estimated activation time had a median of 1 ms and a maximum of 3 ms (r = 0.998; Figure 2b,c), whereas fixed placement at 150 ms gave a median absolute error of 14 ms and maximum of 41 ms. Timing alone improved the calibration template in all 11 control recordings (Figure 2d): aligning the calibration average to the ECG-estimated time raised control SSIM from 0.677 (95% CI 0.630–0.730) to 0.801 (0.765–0.840) and reduced MAE from 0.118 to 0.046. For the two βadp1 recordings, SSIM rose from 0.698 to 0.746 and MAE fell from 0.090 to 0.057.

**Figure 2.**
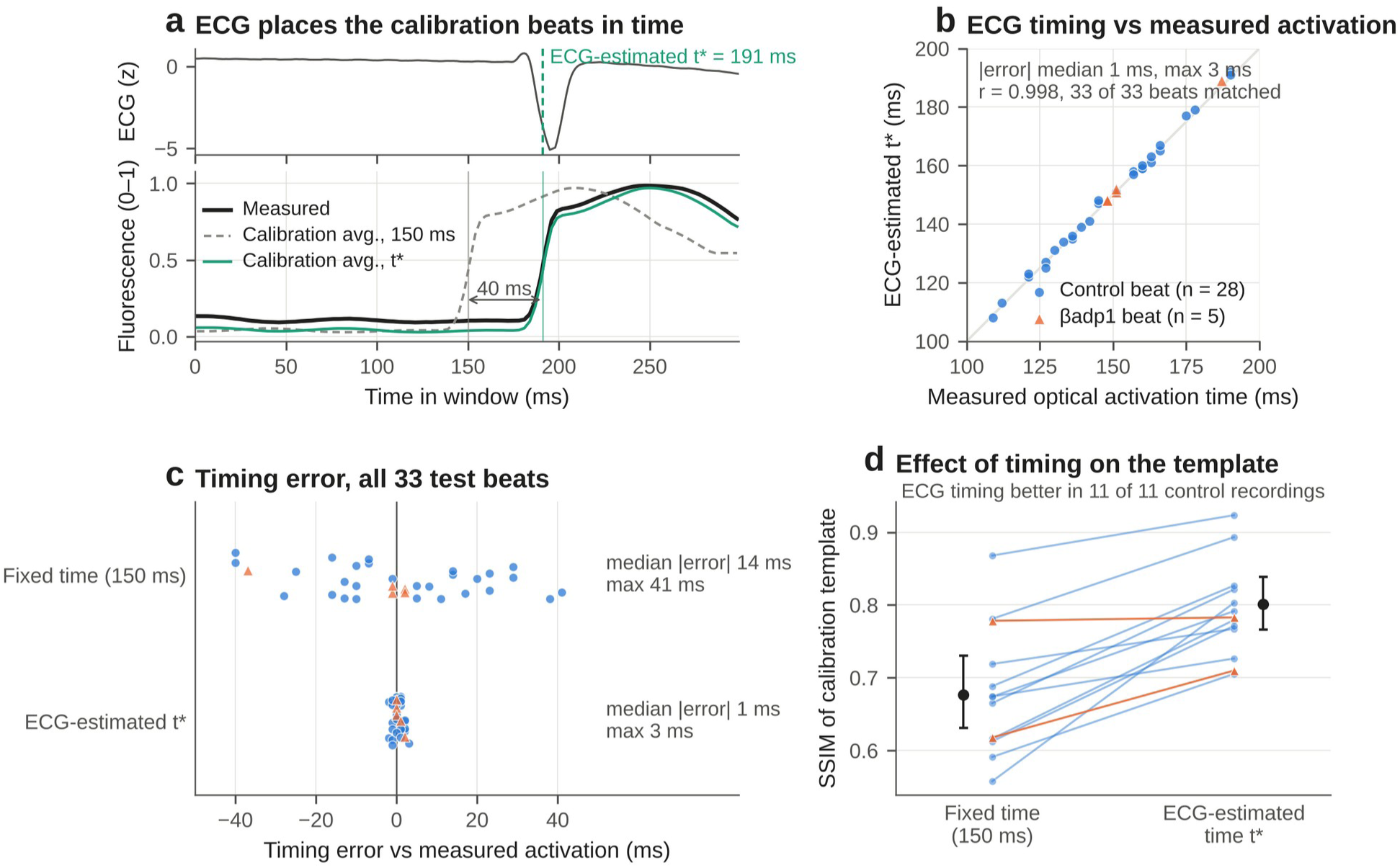
ECG-derived timing of optical activation. **(a)** Example control beat (Recording 7, Sample 33). Top: test-beat ECG with the ECG-estimated activation time t*. Bottom: spatially averaged fluorescence of the measured beat and of the calibration average placed at a fixed 150 ms or at t*; the measured activation occurred 40 ms after 150 ms. **(b)** ECG-estimated t* versus measured optical activation time for all 33 held-out test beats; the grey line is identity. Measured activation time is the time of maximum upstroke slope of the spatially averaged fluorescence (5-point binomial smoothing, 3-ms frames). **(c)** Timing error relative to measured activation for a fixed 150-ms placement and for t*. **(d)** SSIM of the calibration template per recording when placed at 150 ms or at t*; lines connect the same recording (blue, control, n = 11; orange, βadp1, n = 2); black points show the control mean with a 95% bootstrap confidence interval (10,000 resamples of recordings).

### Reconstruction accuracy with two calibration beats

With two calibration beats and ECG timing, control SSIM ranged from 0.916 to 0.927 across the four methods that corrected the timed template (Supplementary Figure S3a,b). The timing-only neural model achieved a control SSIM of 0.927 (95% CI 0.906–0.945) and MAE of 0.0275 (0.0199–0.0357). The template with gain and offset reached 0.925 and 0.0289, the timing ridge 0.922 and 0.0287, and the temporal warp 0.916 and 0.0286. With the full ECG waveform as an additional input, control SSIM was 0.927 and MAE was 0.0277. For the βadp1 recordings, the timing-only neural model achieved SSIM 0.887 and MAE 0.0291, compared with 0.888 and 0.0305 for the template with gain and offset. Representative reconstructions reproduced the timing and spatial pattern of activation (Figure 3; Supplementary Videos 1–2).

**Figure 3.**
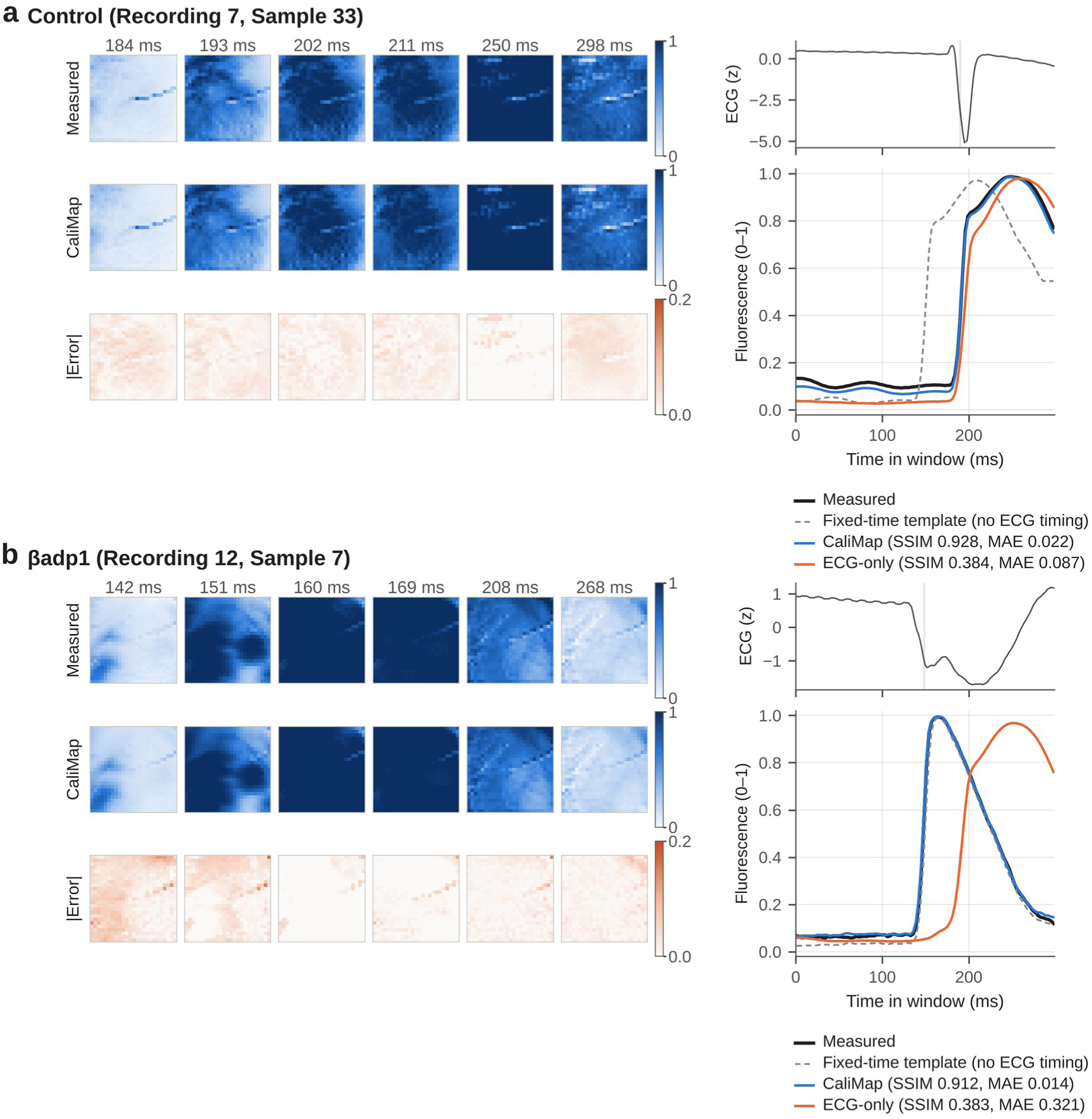
Example reconstructions of held-out beats. (a) Control beat (Recording 7, Sample 33). (b) βadp1 beat (Recording 12, Sample 7). For each beat, rows show the measured optical map, the CaliMap timing-only neural reconstruction and the absolute error on the 25 × 25 storage grid at six times in the 300-ms window. Right panels show the test-beat ECG (z-scored) and the spatially averaged fluorescence for the measured beat, the fixed-time template (calibration beats placed at 150 ms, no ECG timing), CaliMap and the ECG-only model. Examples were chosen by rule, not by appearance: Recording 7 is the median control recording by CaliMap SSIM, and its lower-scoring beat is shown; Sample 7 has the median CaliMap SSIM of the five βadp1 beats. The first five frames are shown at −6, +3, +12, +21 and +60 ms relative to the measured mean upstroke. The final frame is shown at the end of the available window in (a) (298 ms) and at +120 ms in (b). Fluorescence is normalized (0–1), not membrane voltage.

### Activation and repolarization

CaliMap reconstructions preserved the measured activation pattern (Figure 4a). Across the 33 test beats, the reconstructed and measured activation spreads were correlated (r = 0.997; mean absolute difference 0.1 ms; Figure 4b), and APD50 comparison included the 25 beats with measurable recovery in both signals (r = 0.995; mean absolute difference 2.1 ms; Figure 4c). Across control recordings, the per-pixel activation-time error averaged 0.3 ms for CaliMap, compared with 12.2 ms for the selected ECG-only method and 19.3 ms for the training-set mean (Figure 4d). The remaining amplitude errors were smallest around activation and increased during recovery, more than about 100 ms after activation (Supplementary Figure S4).

**Figure 4.**
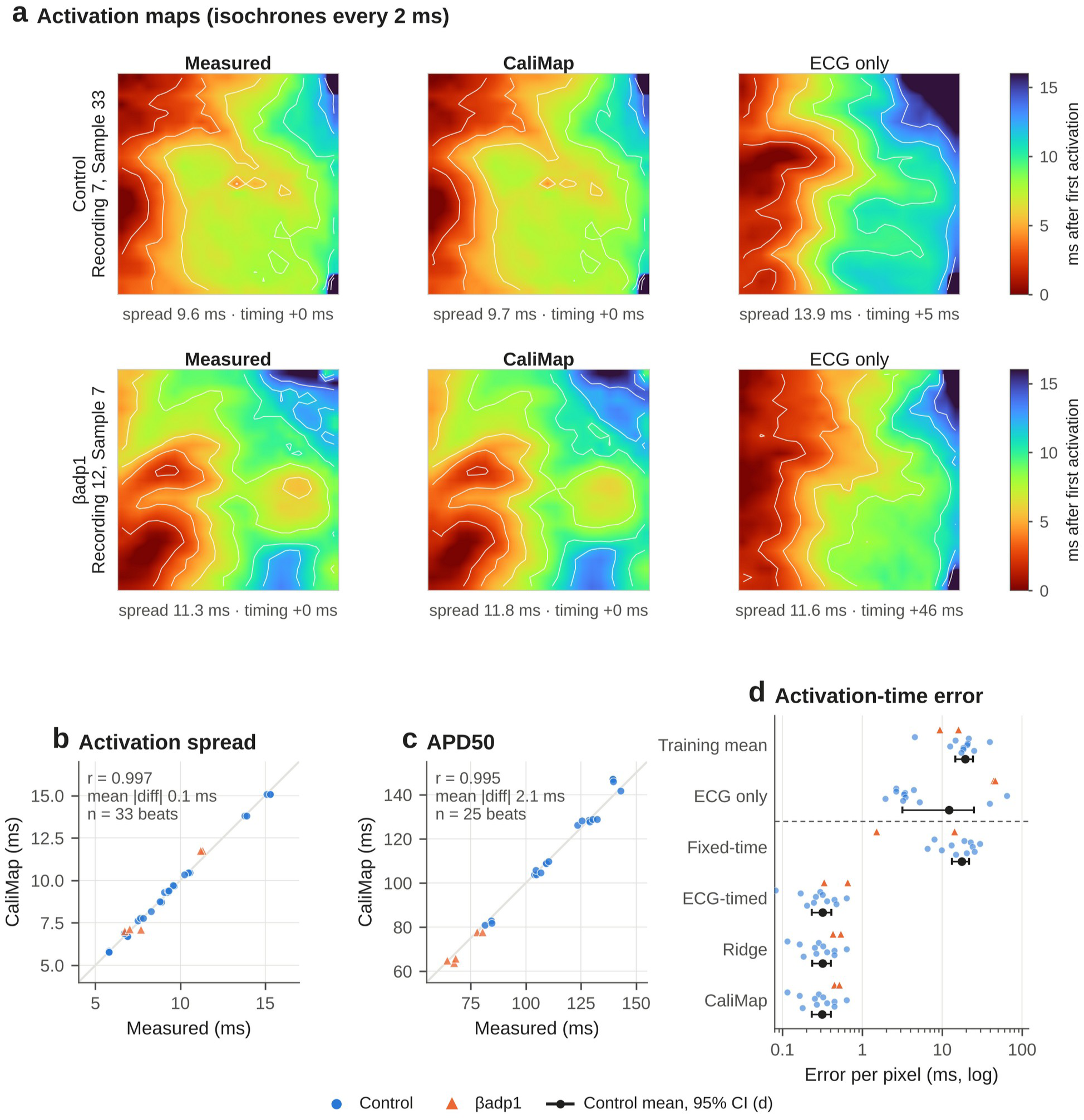
Activation maps and electrophysiological readouts. (a) Activation maps of the example control and βadp1 beats for the measured signal, the CaliMap timing-only neural reconstruction and the ECG-only reconstruction without calibration. The activation time of each pixel is the time of maximum dF/dt after 5-point binomial temporal smoothing, refined between 3-ms frames by parabolic interpolation; each map shows time relative to its own 1st percentile of activation times, with isochrones every 2 ms. Below each map: activation spread (95th − 5th percentile) and timing offset (median activation time relative to the measured map). (b) Activation spread and (c) APD50 (activation to 50% recovery of the spatially averaged signal), measured versus CaliMap; APD50 is shown for the 25 beats in which both signals recovered to 50% within the 300-ms window. (d) Mean per-pixel activation-time error per recording, by method (log scale); the dashed line separates methods without calibration from those using two calibration beats. ECG-timed, ECG-timed template; Ridge, timing-only ridge; CaliMap, CaliMap timing-only neural model. Black points show the control mean with a 95% bootstrap confidence interval (10,000 resamples of recordings).

### One versus two calibration beats

To assess the contribution of the second calibration beat, we repeated the analysis with only the first calibration beat, using the same normalization (from the first beat) in both conditions (Supplementary Figure S3c,d). For control recordings, adding the second beat raised the SSIM of the timing-only neural model from 0.909 to 0.928 (higher in 10 of 11 recordings), while MAE increased from 0.0268 to 0.0276. For the βadp1 recordings, SSIM rose from 0.861 to 0.884, and MAE fell from 0.0351 to 0.0313. The second beat also improved the ECG-timed template (control SSIM 0.722 vs 0.812), whereas the corrected baselines showed smaller gains (template with gain and offset, 0.909 vs 0.926).

### Paired comparison of the neural model with simpler methods

Compared with the ECG-timed template without amplitude correction, the neural model had higher SSIM in all 11 control recordings (Holm-adjusted p = 0.008) and lower MAE in 10 of 11 (p = 0.014). Its advantages over the corrected baselines were small and not statistically significant (Figure 5). Mean SSIM differences were +0.002 versus the template with gain and offset (higher in 6 of 11 recordings; p = 0.64), +0.005 versus the timing ridge (higher in 5, lower in 2, identical in 4; p = 0.51) and +0.012 versus the temporal warp (higher in 7 of 11; p = 0.51). MAE differences were 0.001 or less (all p ≥ 0.40). In the four recordings identical to the timing ridge, validation selected α = 0, so the network made no correction.

**Figure 5.**
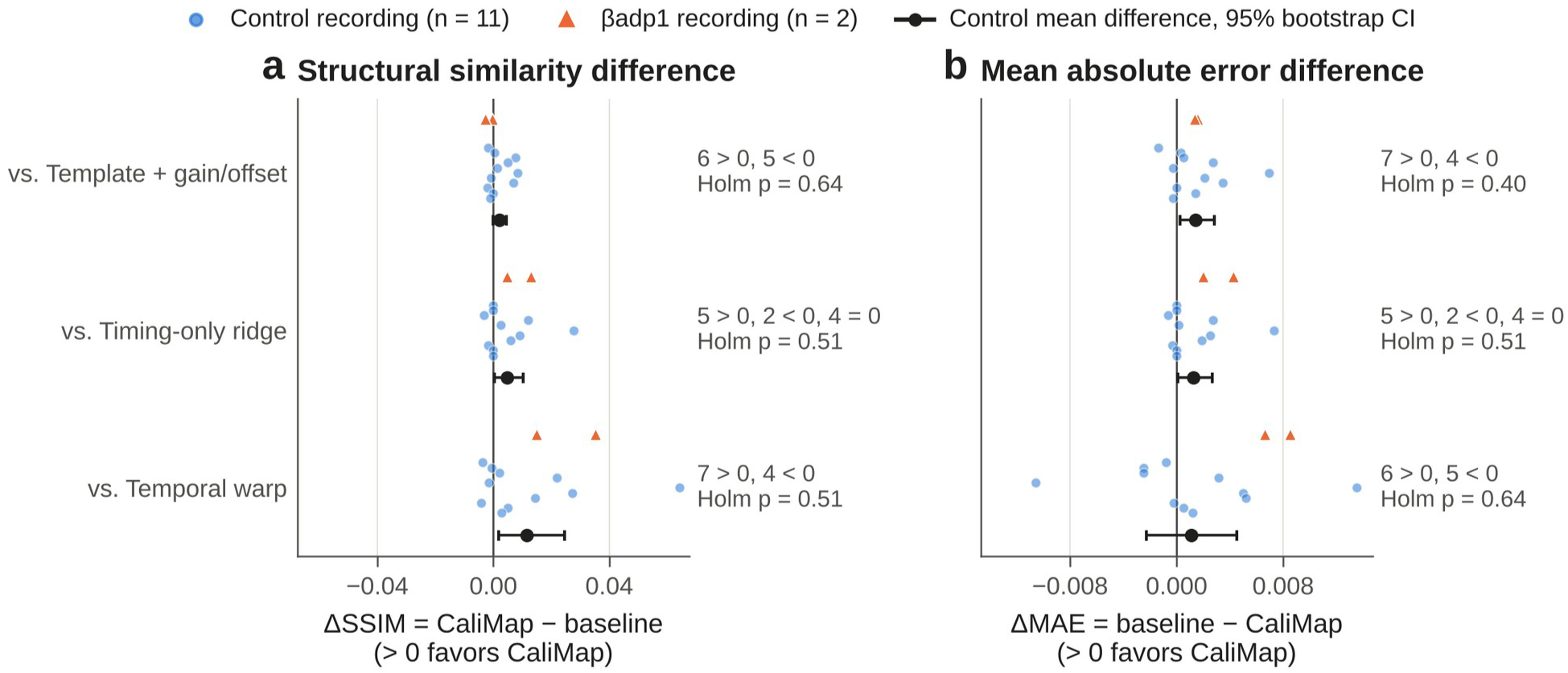
Paired comparison of the CaliMap neural model with simpler calibrated methods. Per-recording differences between the CaliMap timing-only neural model and each baseline for **(a)** SSIM (neural − baseline) and **(b)** MAE (baseline − neural); positive values favor the neural model. Points are recordings (blue, control, n = 11; orange, βadp1, n = 2); black points show the control mean difference with a 95% bootstrap confidence interval (10,000 resamples of recordings, not adjusted for multiple comparisons). Counts give the numbers of control recordings with positive, negative or zero paired differences. Ties occurred when validation selected a network correction of zero. p-values are from two-sided Wilcoxon signed-rank tests on control recordings, Holm-adjusted across eight tests. None of the comparisons shown is significant (Holm p ≥ 0.40). For the ECG-timed template without gain or offset (Supplementary Figure S3a,b), the neural model had higher SSIM in all 11 control recordings (Holm p = 0.008) and lower MAE in 10 of 11 (Holm p = 0.014). βadp1 recordings were not tested (n = 2).

### Reconstruction without optical calibration

Without calibration beats from the test recording, the validation-selected ECG-only method (template matching against training recordings) achieved a control SSIM of 0.409 (95% CI 0.357–0.455) and an MAE of 0.114, as well as a βadp1 SSIM of 0.336 and an MAE of 0.272 (Supplementary Figure S3a,b). Its control SSIM was lower than that of the training-set mean movie (0.463), which uses no information about the test beat, although its control MAE was lower (0.114 vs 0.153). The other ECG-only families performed similarly or worse (Supplementary Table S1). Compared with the calibrated neural model, ECG-only reconstruction lowered control SSIM by 0.518 and increased MAE about four-fold.

## Discussion

This study examined whether ECG and a small set of measured optical beats could reconstruct cardiac optical signals in guinea pig ventricles under control and βadp1-treated conditions. With two calibration beats from the same recording and ECG-derived timing, CaliMap achieved a control SSIM of 0.927 and an MAE of 0.0275. The ECG supplied activation timing, and the two optical reference beats supplied the spatial pattern.

Timing alignment and gain/offset adjustment each raised control SSIM by about 0.12. The ECG-estimated activation time was within 3 ms of the measured optical activation for every test beat, whereas a fixed placement would have been off by up to 41 ms (Figure 2c). Aligning the calibration beats to this time raised control SSIM from 0.677 to 0.801 before any fitted correction. This result suggests that beats within a recording share a spatial pattern that can be reused after timing alignment. Adding gain and offset adjustment raised control SSIM to 0.925.

The neural model achieved higher SSIM than the timed template in all 11 control recordings. Across the three corrected baselines, mean paired SSIM differences ranged from +0.002 to +0.012 (Holm-adjusted p ≥ 0.51, Figure 5). The network started from the ridge baseline and its correction was bounded to ±0.05. Validation selected a correction scale of zero in four control folds, so the network returned the ridge estimate in those folds. In this dataset, an ECG-timed template with gain and offset adjustment may therefore be a practical alternative when computational simplicity is preferred. The timing-only and full-waveform neural models both yielded a control SSIM of 0.927 to three decimal places. Because errors were concentrated in recovery rather than activation (Supplementary Figure S4), reconstructions may be most reliable for activation-based measures, and repolarization measures should be interpreted more cautiously.

Beyond image similarity, the reconstructions preserved measures commonly used to characterize conduction and repolarization. Mean absolute differences were 0.1 ms for activation spread and 2.1 ms for APD50. Across control recordings, mean per-pixel activation-time error was 0.3 ms for CaliMap and 12.2 ms for ECG-only reconstruction (Figure 4). These measures were limited by the 3-ms frame interval, the 25 × 25 grid, and the 300-ms window: activation spread is reported in milliseconds rather than as a conduction velocity, and APD50 could be measured in 25 of the 33 beats.

A single volume-conducted ECG reflects the summed electrical activity of the whole heart, and recovering a spatial map from it is an underdetermined inverse problem, which electrocardiographic imaging addresses with many body-surface leads and anatomical models.^24^ Data-driven approaches have been explored for this problem with multi-lead inputs.^25^ With one lead, the validation-selected method reached an SSIM of 0.409 in controls and 0.336 in βadp1-treated recordings.

CaliMap achieved an SSIM of 0.887 in the βadp1 recordings. Prior experiments reported slower conduction after βadp1 exposure.^3^ With normalization fixed to the first calibration beat, adding the second beat increased SSIM from 0.861 to 0.884 in the treated recordings and from 0.909 to 0.928 in controls.

These findings may be relevant to the evaluation of cardiac biomaterials. Optical mapping is widely used to assess conduction in engineered and biomaterial-treated cardiac tissue,^7,26^ but repeated imaging can be limited by dye exposure, illumination-related effects and motion.^4,5^ A calibration-assisted approach could, in principle, reduce the amount of optical imaging needed by combining brief optical recordings with continuous ECG. Testing this would require calibration and test beats acquired in separate sessions and in tissue treated with biomaterials, neither of which was examined here.

The 33 test beats came from 13 retrospectively selected recordings, including five beats from two βadp1-treated recordings. The number of distinct hearts could not be verified. Each test beat and its two optical reference beats came from the same approximately 2-s recording, so performance across recording sessions remains to be established.

The same framework could be extended to other signals and recording modalities. The network used here already includes an optional video branch, which was inactive in this study because no video was available (Supplementary Figure S2). Multi-lead ECG could provide spatial as well as timing information about activation, and brightfield video of the contracting heart reflects mechanical activity driven by intracellular calcium. Combining multi-lead ECG and brightfield video with a small number of calibration beats from calcium imaging could therefore support reconstruction of calcium maps with reduced fluorescence imaging. Zebrafish are a promising setting for this approach, because their hearts can be imaged volumetrically during contraction and ECG can be recorded alongside optical mapping.^1,2,6^ Developing such methods will require datasets in which multi-lead ECG, brightfield video and calcium imaging are acquired simultaneously and synchronized in hardware.

## Conclusion

In isolated guinea pig hearts, ECG-derived timing combined with two optical calibration beats from the same recording reconstructed held-out optical beats with a control SSIM of 0.927 and MAE of 0.0275, whereas ECG alone yielded a control SSIM of 0.409 and MAE of 0.114. Timing alignment and gain/offset adjustment of the calibration beats each raised control SSIM by about 0.12, and the neural network added 0.002 to 0.012 in mean SSIM over the corrected baselines. These results suggest that brief optical calibration combined with continuous ECG may reduce the optical imaging needed to monitor cardiac electrical activity, including in biomaterial-treated tissue. Validation in larger, hardware-synchronized datasets with calibration from separate sessions is needed.

## Data availability

The raw optical mapping and ECG recordings are publicly available from the Dryad Digital Repository (doi:10.5061/dryad.10351qn). Derived analysis windows, model predictions and evaluation outputs will be deposited in a public repository upon publication and are available from the corresponding author on reasonable request.

## Code availability

The analysis code will be made publicly available upon publication and is available from the corresponding author on reasonable request.

## CRediT authorship contribution statement

Mishu Devadasan: Validation, Formal analysis, Visualization, Writing – original draft. Junhan Xiao: Validation, Writing – review and editing. Prasanth Tata: Validation, Writing – review and editing. Hyunsuk Ko: Methodology, Writing – review and editing. Hung Cao: Conceptualization, Supervision, Writing – review and editing. Juhyun Lee: Conceptualization, Methodology, Software, Supervision, Writing – review and editing.

## Declaration of generative AI and AI-assisted technologies in the writing process

During the preparation of this work, the authors used Claude (Anthropic) to assist with drafting and editing text, checking methods against the analysis code, and preparing figures. After using this tool, the authors reviewed and edited the content as needed and take full responsibility for the content of the publication.

## Acknowledgments

We thank the authors of Veeraraghavan et al. (2018) for making their optical mapping and ECG recordings publicly available.

## References

1. Saberigarakani A, Patel RP, Almasian M, Zhang X, Brewer J, Hassan SS, Chai J, Lee J, Fei B, Yuan J, et al. Volumetric imaging and computation to explore contractile function in zebrafish hearts. Cell Rep. Methods. 2025;5:101113.

2. Lin E, Craig C, Lamothe M, Sarunic MV, Beg MF, Tibbits GF. Construction and use of a zebrafish heart voltage and calcium optical mapping system, with integrated electrocardiogram and programmable electrical stimulation. Am. J. Physiol.-Regul. Integr. Comp. Physiol. 2015;308:R755–R768.

3. Veeraraghavan R, Hoeker GS, Alvarez-Laviada A, Hoagland D, Wan X, King DR, Sanchez-Alonso J, Chen C, Jourdan J, Isom LL, et al. The adhesion function of the sodium channel beta subunit (β1) contributes to cardiac action potential propagation. eLife. 2018;7:e37610.

4. Fedorov VV, Lozinsky IT, Sosunov EA, Anyukhovsky EP, Rosen MR, Balke CW, Efimov IR. Application of blebbistatin as an excitation-contraction uncoupler for electrophysiologic study of rat and rabbit hearts. Heart Rhythm. 2007;4:619–626.

5. Kanaporis G, Martišienė I, Jurevičius J, Vosyliūtė R, Navalinskas A, Treinys R, Matiukas A, Pertsov AM. Optical mapping at increased illumination intensities. J. Biomed. Opt. 2012;17:096007.

6. Torres RST, Huang M-H, Benomar M, Le T, Etchells T, Xu X, Lau MPH, Cao H. Zebra II as A Novel System to Record Electrophysiological Signals in Zebrafish. J. Vis. Exp. 2024;e67066.

7. Mihic A, Cui Z, Wu J, Vlacic G, Miyagi Y, Li S-H, Lu S, Sung H-W, Weisel RD, Li R-K. A conductive polymer hydrogel supports cell electrical signaling and improves cardiac function after implantation into myocardial infarct. Circulation. 2015;132:772–784.

8. Veeraraghavan R, Hoeker GS, Alvarez-Laviada A, Hoagland D, Wan X, King DR, Sanchez-Alonso J, Chen C, Jourdan J, Isom LL, et al. Data from: The adhesion function of the sodium channel beta subunit (β1) contributes to cardiac action potential propagation. Dryad Digital Repository. 2018. doi:10.5061/dryad.10351qn.

9. Hoerl AE, Kennard RW. Ridge regression: biased estimation for nonorthogonal problems. Technometrics. 1970;12:55–67.

10. Byrd RH, Lu P, Nocedal J, Zhu C. A limited memory algorithm for bound constrained optimization. SIAM J. Sci. Comput. 1995;16:1190–1208.

11. He K, Zhang X, Ren S, Sun J. Deep residual learning for image recognition. Proc. IEEE Conf. Comput. Vis. Pattern Recognit. 2016:770–778.

12. Elfwing S, Uchibe E, Doya K. Sigmoid-weighted linear units for neural network function approximation in reinforcement learning. Neural Netw. 2018;107:3–11.

13. Loshchilov I, Hutter F. Decoupled weight decay regularization. Int. Conf. Learn. Represent. 2019.

14. Loshchilov I, Hutter F. SGDR: stochastic gradient descent with warm restarts. Int. Conf. Learn. Represent. 2017.

15. Wang Z, Bovik AC, Sheikh HR, Simoncelli EP. Image quality assessment: from error visibility to structural similarity. IEEE Trans. Image Process. 2004;13:600–612.

16. Efron B. Bootstrap methods: another look at the jackknife. Ann. Stat. 1979;7:1–26.

17. Wilcoxon F. Individual comparisons by ranking methods. Biom. Bull. 1945;1:80–83.

18. Holm S. A simple sequentially rejective multiple test procedure. Scand. J. Stat. 1979;6:65– 70.

19. Harris CR, Millman KJ, van der Walt SJ, Gommers R, Virtanen P, Cournapeau D, et al. Array programming with NumPy. Nature. 2020;585:357–362.

20. Virtanen P, Gommers R, Oliphant TE, Haberland M, Reddy T, Cournapeau D, et al. SciPy 1.0: fundamental algorithms for scientific computing in Python. Nat. Methods. 2020;17:261– 272.

21. Paszke A, Gross S, Massa F, Lerer A, Bradbury J, Chanan G, et al. PyTorch: an imperative style, high-performance deep learning library. Adv. Neural Inf. Process. Syst. 2019;32:8024–8035.

22. van der Walt S, Schönberger JL, Nunez-Iglesias J, Boulogne F, Warner JD, Yager N, et al. scikit-image: image processing in Python. PeerJ. 2014;2:e453.

23. Hunter JD. Matplotlib: a 2D graphics environment. Comput. Sci. Eng. 2007;9:90–95.

24. Ramanathan C, Ghanem RN, Jia P, Ryu K, Rudy Y. Noninvasive electrocardiographic imaging for cardiac electrophysiology and arrhythmia. Nat. Med. 2004;10:422–428.

25. Karoui A, Bendahmane M, Zemzemi N. Cardiac activation maps reconstruction: a comparative study between data-driven and physics-based methods. Front. Physiol. 2021;12:686136.

26. Radisic M, Fast VG, Sharifov OF, Iyer RK, Park H, Vunjak-Novakovic G. Optical mapping of impulse propagation in engineered cardiac tissue. Tissue Eng. Part A. 2009;15:851–860.

