## Supplementary Material (Tables S1-S2, Figures S1-S4) for "ECG-guided reconstruction of cardiac optical signals with optical calibration"


### Supplementary Table S1. ECG-only reconstruction methods

Recording-wise cross-validation (33 test beats); scores averaged within each recording, then recordings weighted equally. The calibrated CaliMap model is shown for reference.

| Method | Control SSIM | Control MAE | βadp1 SSIM | βadp1 MAE |
| --- | --- | --- | --- | --- |
| ECG template matching (selected on validation) | 0.409 | 0.114 | 0.336 | 0.272 |
| ECG neural network | 0.382 | 0.127 | 0.432* | 0.190* |
| ECG kernel regression | 0.353 | 0.141 | 0.440 | 0.195 |
| Training-set mean movie (no ECG) | 0.463 | 0.153 | 0.432 | 0.190 |
| CaliMap timing-only neural model (two calibration beats) | 0.927 | 0.028 | 0.887 | 0.029 |

*In the βadp1 fold, validation selected the untrained network (step 0), so its output equals the training-set mean.

### Supplementary Table S2. Fixed split

Training Recordings 1–7, validation Recordings 8–9, test Recordings 10–13 (6 control beats from 2 recordings and 5 βadp1 beats from 2 recordings). Scores averaged within each recording, then recordings weighted equally.

| Method | Control SSIM | Control MAE | βadp1 SSIM | βadp1 MAE |
| --- | --- | --- | --- | --- |
| Fixed-time template | 0.670 | 0.125 | 0.698 | 0.090 |
| ECG-timed template | 0.806 | 0.037 | 0.746 | 0.057 |

| Method | Control SSIM | Control MAE | βadp1 SSIM | βadp1 MAE |
| --- | --- | --- | --- | --- |
| Template with gain and offset | 0.947 | 0.019 | 0.876 | 0.034 |
| Timing ridge | 0.947 | 0.017 | 0.878 | 0.033 |
| Temporal warp | 0.940 | 0.019 | 0.862 | 0.037 |
| CaliMap timing-only neural model | 0.947 | 0.017 | 0.884 | 0.031 |
| CaliMap full-waveform neural model | 0.947 | 0.017 | 0.885 | 0.030 |
| ECG only (selected on validation) | 0.491 | 0.074 | 0.337 | 0.271 |

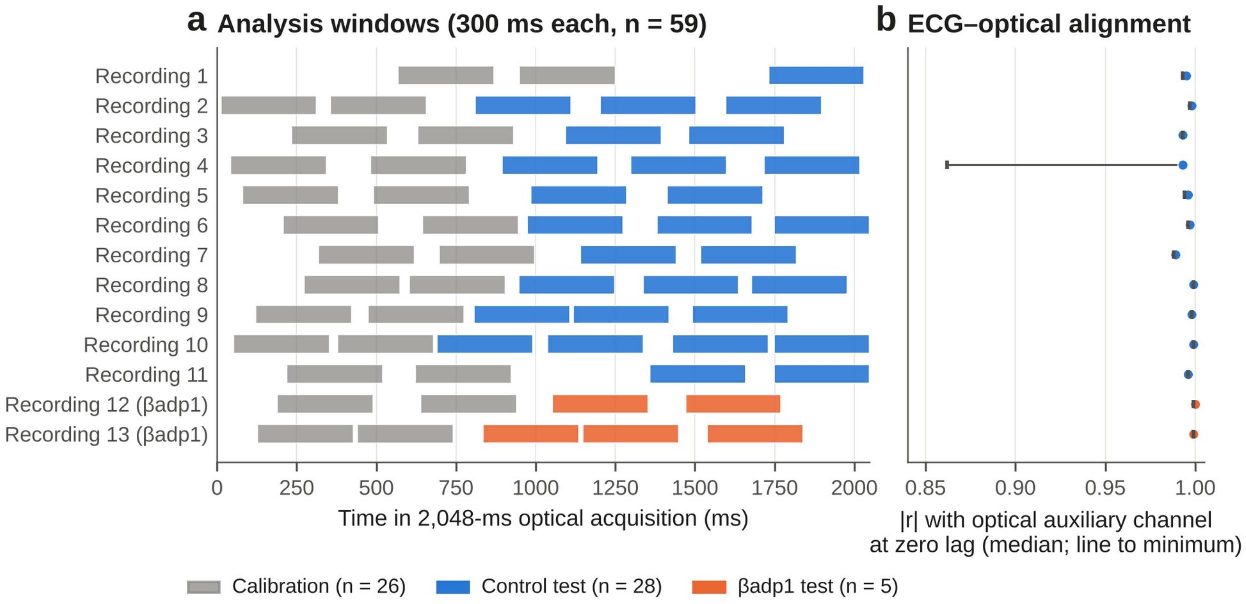


**Supplementary Figure S1. Analysis windows and ECG–optical alignment. (a)** Position of the 59 analysis windows within each 2,048-ms optical acquisition. The two chronologically first windows of each recording served as calibration beats (grey); the remaining windows were test beats (blue, control; orange, βadp1). **(b)** Agreement between the aligned ECG and the optical file's auxiliary electrical channel at zero lag: median $|r|$ across each recording's windows (dot) and minimum (end of line).

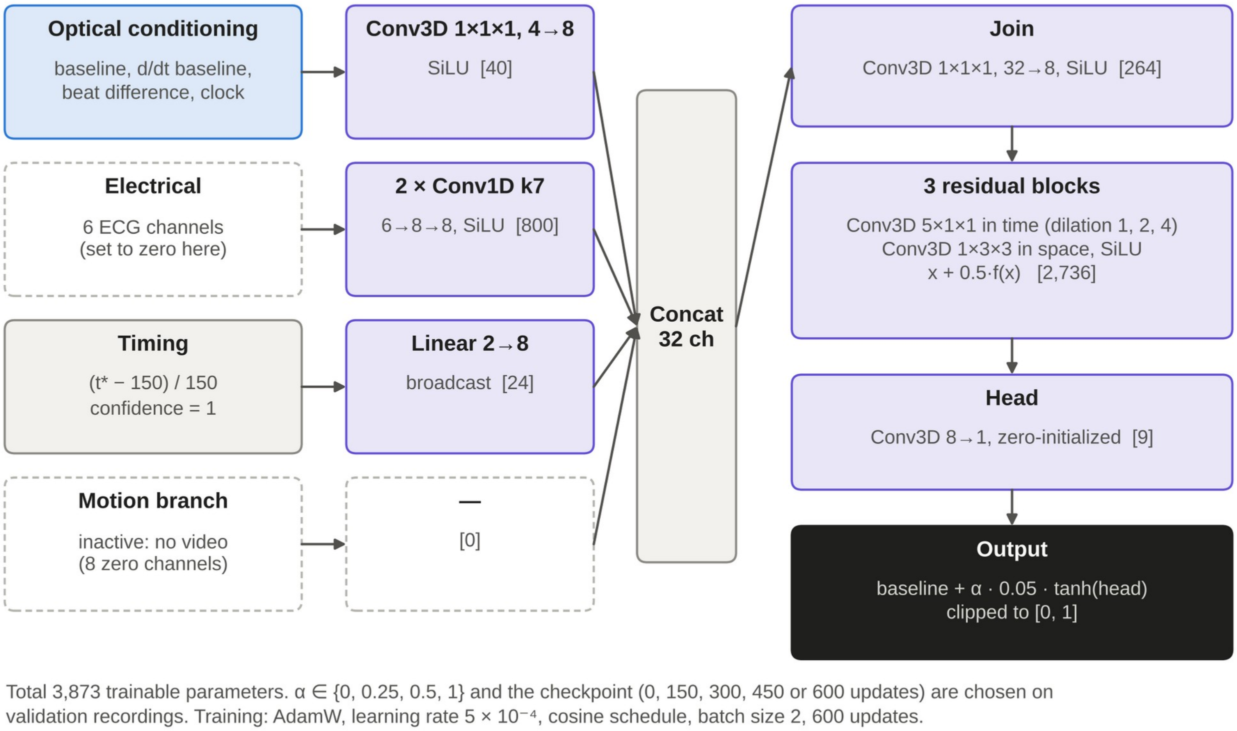



**Supplementary Figure S2. Residual network of the CaliMap timing-only neural model.** The network has 3,873 trainable parameters (counts in brackets). In this model the six ECG channels are set to zero, so ECG enters only through $t^*$; the timing input is $(t^* - 150)/150$ with a constant confidence of 1. The motion branch is inactive (no video input). For baseline $B$ and head output $h$, the bounded correction is $\delta = 0.05 \tanh(h)$. The corrected signal is clipped first, $C = \text{clip}(B + \delta, 0, 1)$. The final output is $Y = B + \alpha(C - B)$, with $\alpha \in \{0, 0.25, 0.5, 1\}$ selected on validation recordings.

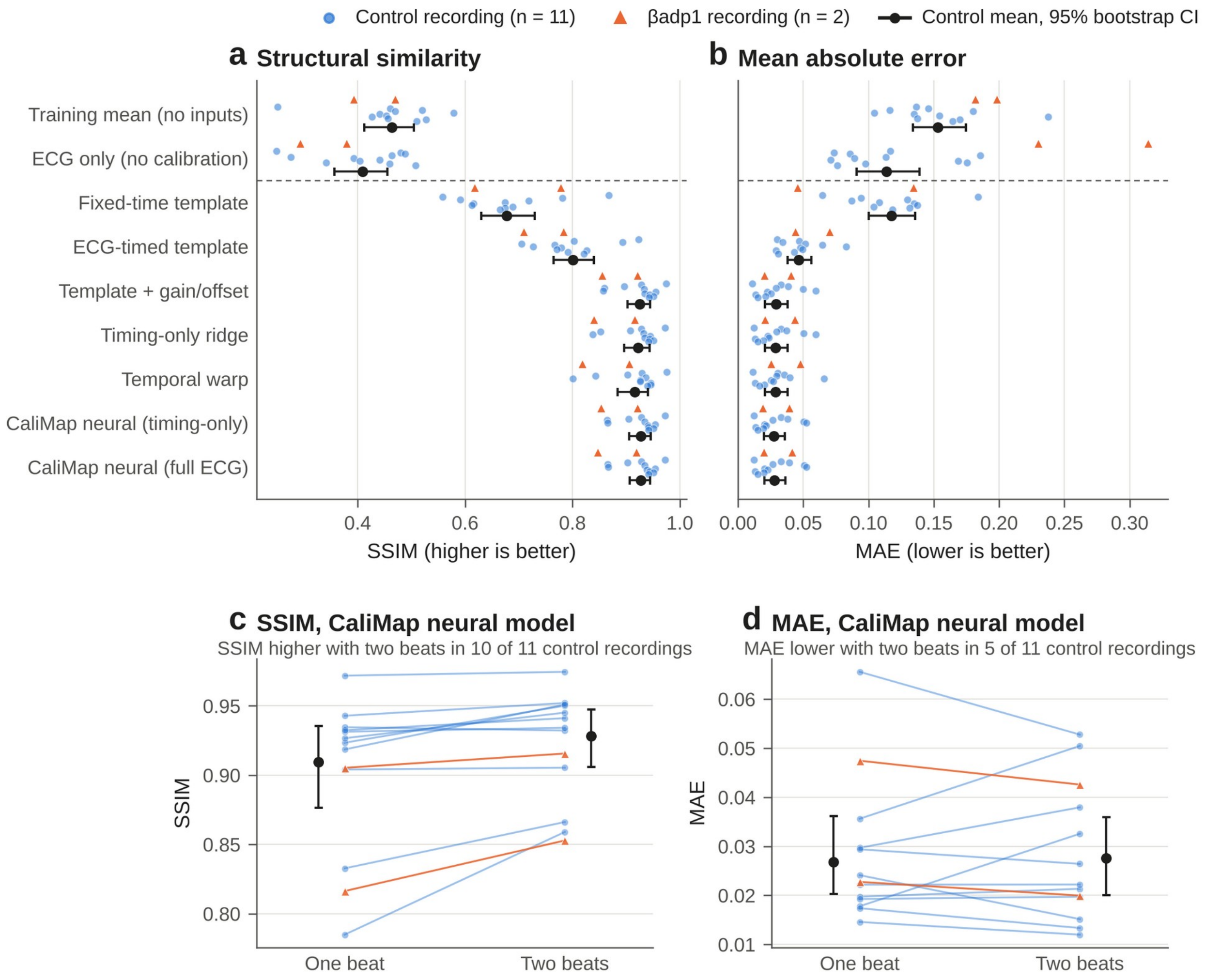


**Supplementary Figure S3. Reconstruction accuracy by method and number of calibration beats. (a)** Structural similarity (SSIM) and **(b)** mean absolute error (MAE) on normalized fluorescence for the 33 held-out test beats (recording-wise cross-validation). Each point is one recording (blue circles, control, $n = 11$; orange triangles, βadp1, $n = 2$), with beats averaged within each recording first. Black points show the control mean with a 95% bootstrap confidence interval (10,000 resamples of recordings). Rows above the dashed line use no optical calibration from the test recording: the training-set mean movie and the best ECG-only model selected on validation. Rows below the dashed line use two calibration beats from the same recording. **(c)** SSIM and **(d)** MAE of the CaliMap timing-only neural model with one or two calibration beats; lines connect the same recording. Both conditions used the normalization from the first calibration beat, so values differ slightly from **(a)** and **(b)**.

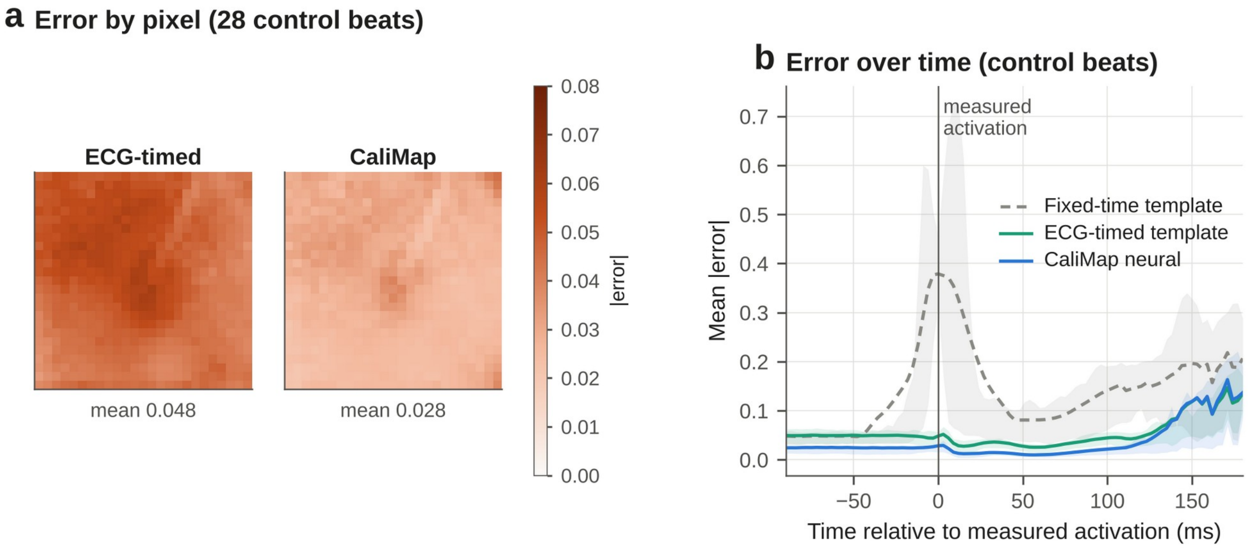


**Supplementary Figure S4. Spatial and temporal distribution of reconstruction error. (a)** Mean absolute error per pixel over the 28 control test beats for the ECG-timed template and the CaliMap timing-only neural model (same color scale). **(b)** Mean absolute error over pixels versus time relative to the measured activation for control beats (line, mean; band, interquartile range across beats). Each beat contributes only at times covered by its 300-ms window. Errors of the ECG-timed methods were lowest around activation and increased during recovery, more than about 100 ms after activation.

### Supplementary Videos

**Supplementary Video 1.** Reconstruction of a held-out control beat (Recording 7, Sample 33). Left to right: measured normalized fluorescence; CaliMap timing-only neural reconstruction; ECG-only reconstruction without calibration; absolute error of the neural reconstruction. Bottom: test-beat ECG and spatially averaged fluorescence, with the current time marked. The 300-ms window (100 frames) is played at 10 frames/s, about 33 times slower than real time. (File: Supplementary_Video_1.mp4)

**Supplementary Video 2.** Reconstruction of a held-out βadp1 beat (Recording 12, Sample 7). Panels as in Supplementary Video 1. The 300-ms window (100 frames) is played at 10 frames/s, about 33 times slower than real time. (File: Supplementary_Video_2.mp4)
